# Aging Makes *C. elegans* Slip Laterally

**DOI:** 10.64898/2026.12.04.771400

**Authors:** Yishun Zhou, Eleni Gourgou, Shai Revzen

**Affiliations:** University of Michigan, Ann Arbor; Department of Robotics; Wayne State University, Detroit; Department of Biological Sciences; University of Michigan, Ann Arbor; Department of Electrical Engineering & Department of Ecology and Evolutionary Biology

## Abstract

A decline in locomotion ability is a ubiquitous feature of animal aging; however, the biomechanical underpinnings remain poorly understood. Here, we combine longitudinal measurements of individual adult *Caenorhabditis elegans* with a multi-segment biomechanical model that describes the dynamic interaction between the nematode’s body and its environment. Using Bayesian optimization, we infer model parameters from locomotion measurements obtained from individual animals on successive days throughout adulthood as they crawl on agar. We find that drag asymmetry – the ratio of transverse to longitudinal drag – decreases rapidly during the first days of adulthood, from a median of 50.73 (*IQR* : 38.40 *−* 67.63) on day 1 to 12.71 (*IQR* : 11.08 *−* 16.44) on day 5. These results reveal that age-related decrease in frictional asymmetry is a biomechanical correlate of aging in this species, and could be a biomechanical cause for declining locomotor performance with age. Our findings provide a mechanistic framework for measuring age-dependent changes in locomotor behavior of *C. elegans*, allowing several hypotheses of mechanical and neural decline to be disentangled.

## I. INTRODUCTION

An animal’s ability to successfully exploit its habitat strongly depends on its locomotor abilities [1, 2], which are shaped in turn by mechanical interactions between the body and the environment. Age-related changes and overall decline of locomotion are a common feature of aging across many animal species [3, 4], yet the biomechanical mechanisms underlying these changes remain poorly understood. Here we focus on body-environment interactions that determine the locomotor behavior of the nematode *Caenorhabditis elegans*, one of the best studied animals in neurobiology [5–8], the biology of aging [9, 10], and biomechanics [11], and a successful model in neurorobotics [1, 12–14].

*C. elegans* nematodes perform an undulatory motion and propel their body forward by generating forces against the medium that surrounds them [15]. In low-viscosity media, e.g. a droplet of water, *C. elegans* uses a thrashing motion, while in high-viscosity media, e.g. on agar surface, it adopts a crawling motion [6, 16]. Experimental and computational results suggest that both these gaits are the expression of a single parametric behavior that is continuously adapted and is governed by the same underlying control mechanism [16].

Locomotor performance declines as nematodes age [17]. The frequency of a nematode’s sinusoidal body undulations decreases linearly [18], body undulations are less coordinated [19, 20], and nematode speed progressively diminishes [21]. By the time nematodes reach day 10 or 11 of their adult life (late middle-aged to old), their overall mobility is significantly reduced [22].

Age-related changes in *C. elegans* locomotion have been mainly attributed to a general decline in their neuromuscular system [21]. As they age, nematodes exhibit loss of mass in their body wall muscles, as well as muscle function deterioration, which have been proposed to contribute to the observed locomotor decline of mid-late life [22]. Deterioration of neuromuscular coordination [17] and functional aging of the nervous system also play a critical role in age-dependent decline of nematode locomotor performance [21].

Despite these findings, it remains unclear to what extent neuronal versus mechanical deterioration is the cause of the observed overall decline in nematode locomotion. Specifically age-related changes in the biomechanical properties of the nematodes’ body have not been extensively explored, even though the latter are the very means of generating the forces that propel the body against its surrounding media [23].

Several models that successfully capture and reproduce nematode locomotion have been proposed. Niebur and Erdős modeled the nematode as an undulating soft segmented cylinder [24]. In Boyle *et al*. [25] and Izquierdo and Beer [26], the authors integrated neuromuscular control with sensory feedback and a mechanical model. The biomechanical parameters used in these models were mostly derived from restrained or immobilized animals [23, figure 1] or were purely theoretical (Niebur and Erdős [24, Table 2], Boyle *et al*. [25, Eqn. 1]), an approach that may not accurately capture the parameters of freely moving animals. Following a different strategy, in Keaveny and Brown [27], optimization methods and a purely kinematic (“Purcell swimmer”) model reproduced the translational motion of the nematodes by fitting effective drag parameters to individual animal trials. All the above studies provided valuable insights but did not link biomechanical properties to animals’ age or to age-related changes in locomotor behavior. Our work here aims to fill this gap by employing an ontogenetic study of biomechanical parameters of individual crawling nematodes, collected over consecutive days throughout their adult life.

**FIG. 1.**
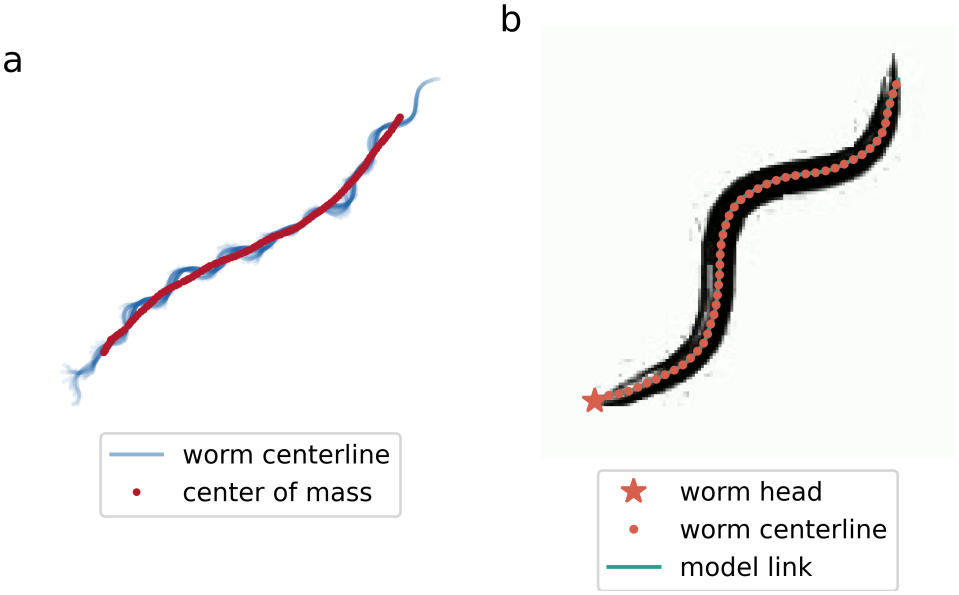
Representative nematode locomotion data. (a) Overlaid body postures at successive time points, indicating centerline (thin blue lines) and center of mass (red dots), as used in the Tierpsy tracker (see Methods). (b) One video frame showing the nematode body, extracted centerline points (orange dots) and head position (blue star), and the multi-segment model (teal lines).

Advances in data-driven methods have allowed researchers to estimate parameters in complex biological systems that are otherwise challenging to measure directly [28]. Among these methods, Bayesian Optimization (BO) allows for flexible modeling of the objective function and nuanced control of exploration vs. exploitation, through the choice of acquisition function. Bayesian Optimization using a Gaussian Process (BO-GP) [29] constructs and iteratively refines a GP model for the objective function, and uses the GP’s variance to inform the acquisition function. BO-GP is effective at global optimization with noisy objective functions even where derivatives are unavailable or the structure of the objective landscape is poorly understood [30]. These properties lead us to use BO-GP for parameter estimation from our experimental data.

Recently, work by Pidde *et al*. [31] established that *C. elegans* actively sense and regulate their mechanical coupling to the substrate during locomotion, highlighting the importance of frictional interactions for effective propulsion. Our work studies the age-dependence of such frictional interaction.

Here we present several contributions.

First, we present a model for the mechanical interaction between *C. elegans* and its environment. Our model takes in the real-time shape-change sequence of the nematode, generates reaction forces from the surrounding medium, and computes the net forces and torques that move the animal. Our approach isolates the body-environment mechanical interaction component of locomotion, since its input is the body shape, regardless of how it was brought about by the neuromuscular system of the animal. Holding the environment constant, the parameters of this body-environment interaction thus represent the underlying mechanical properties of the nematodes’ bodies as they age.

Second, we provide a BO-GP process for estimating the parameters that minimize the prediction error, taking the shape change sequence to net body motion. This process is efficient and accurate enough to converge after a few short one-cycle segments of crawling data, allowing changes in biomechanical parameters to be studied over time.

Third, and most importantly, using this model and estimation procedure, we discovered that in *C. elegans* an aging-dependent change in drag asymmetry accounts for a significant reduction of translational speed, starting in the early days of adulthood.

## II. METHODS

### A. Experimental setup and nematode recording

We maintained wild type N2 *C. elegans* nematodes at 20^*°*^*C* on standard NGM (Nematode Growth Medium) plates, seeded with *E. coli* OP50 [32]. We obtained synchronized cultures [32] and recorded a total of 15 nematodes on day 1 (L4+1) through day 10 (L4+10) of their adult life. To obtain the recordings used in the present study, we transferred a nematode from the culture NGM plate into an unseeded NGM plate, the “assay plate”. We allowed the nematode to acclimatize for 3 minutes before starting the recording, for which we used a SZ61 microscope, a DP22 camera and CellSens imaging software (all from Olympus - Evident). We did not use a motorized stage; when the nematode left the field of view, we slid the plate back manually to bring the animal in frame. For the analysis, we spliced out frames in which the plate was moving. We recorded each crawling nematode for 5–15 minutes in total, 13.82 frames/sec, 1920 *×* 1440 resolution, in AVI format compressed using the MPEG-4 codec (Advanced Simple Profile) at *∼* 1013 *kb/s* using *yuv*420*p* color format.

### B. Geometry of the multi-segment nematode swimmer

Although nematodes can locomote and burrow in 3D [33] and their heads sweep and move in all directions, the rest of the body can move only in the dorsoventral plane [34]. In our experiments, nematodes were crawling on NGM plates, which restricted their locomotion primarily to the horizontal plane, except for the shallow grooves formed on the agar surface by the nematodes’ moving body [35]. Therefore in our model we considered only the horizontal projection of the nematode’s locomotion on a plane parallel to the surface of the NGM plate.

We processed the videos using the Tierpsy Tracker [36] to extract 49 points along the nematode’s centerline in each video frame (see figure 1 and Video 1). We took these points as the midpoints of 49 body segments, whose orientations we estimated from the differences between neighboring centerline points. We converted these into a multi-segment model state (see figure 2), by fixing the length of segments at the median distance between body centerline points. We placed the center of each segment on a centerline point, with segment angle at the mean angle of the adjacent centerline point differences, except for the first and last segments, whose angle was given by a single point difference. Unlike many similar models [37, 38], the body segments are unattached – we did not constrain their endpoints to each other (see figure 1).

**FIG. 2.**
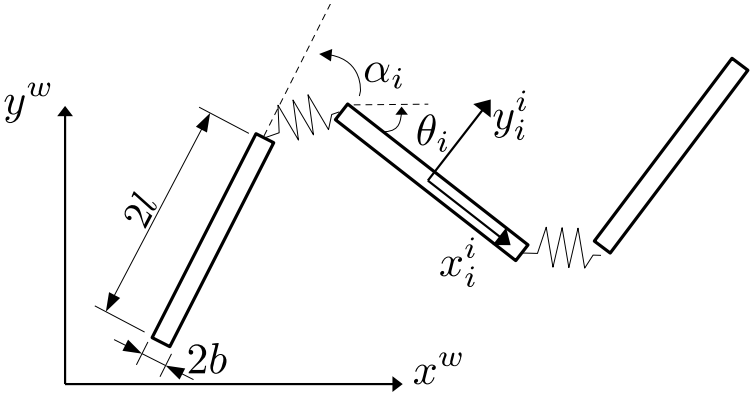
3-segment swimmer model. Each segment is assumed a cylinder with 2*l* as its length and 2*b* as its diameter. A linear spring connects consecutive segments. We denote the world frame by *w* and the *i*-th segment frame by *i* in superscript (*·*^*i*^). In the world frame, the position of segment *i* is *x*_*i*_, *y*_*i*_, while the angle of segment *i* with respect to *x*^*w*^ is *θ*_*i*_. We denote by *α*_*i*_ the relative angle between segment *i* and segment *i −* 1. Our swimmer model consisted of 49 segments similarly related.

Although we refer to our model nematode as “swimmer” due to its conceptual basis in the Purcell swimmer [37], we use it to model a nematode that crawls on an agar surface, rather than an animal that freely swims in a viscous fluid. Our swimmer (see figure 2) is composed of 49 rigid cylinder-shaped segments connected with springs. The shape of the nematode is captured by the relative positions of the segments, and its stiffness is modeled by the springs connecting them. We defined a non-moving world frame *w* and chose generalized coordinates for each segment *i* as *q*_*i*_ = (*x*_*i*_, *y*_*i*_, *θ*_*i*_) *∈* SE(2) as the position in the world frame and rotation relative to the x-axis of the world frame. These *q*_*i*_ were represented using a transformation matrix 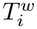 from the segment *i* frame to the world frame.

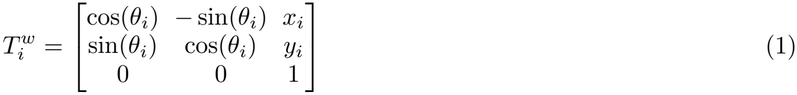

### C. Swimmer equation of motion

We assumed that a thin film of water separates the nematode from the agar surface and partially encapsulates the body during crawling. Because the animal does not break through the surface nor move up or down relative to it, we assumed that surface tension effects balance out to near zero. Each segment of the swimmer experiences viscous drag from the surrounding medium, as well as elastic forces from the springs that connect the adjacent segments (see free body diagram in figure 3). The equation of motion of the *i*-th segment is thus given by:

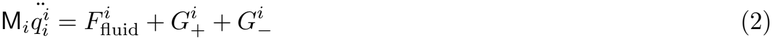

where *G* is the force from the spring, *F* is the force from the fluid, and M_*i*_ is the inertia matrix

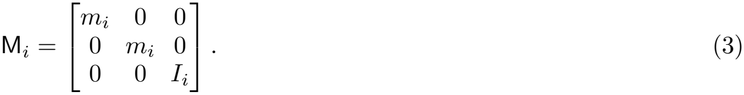

**FIG. 3.**
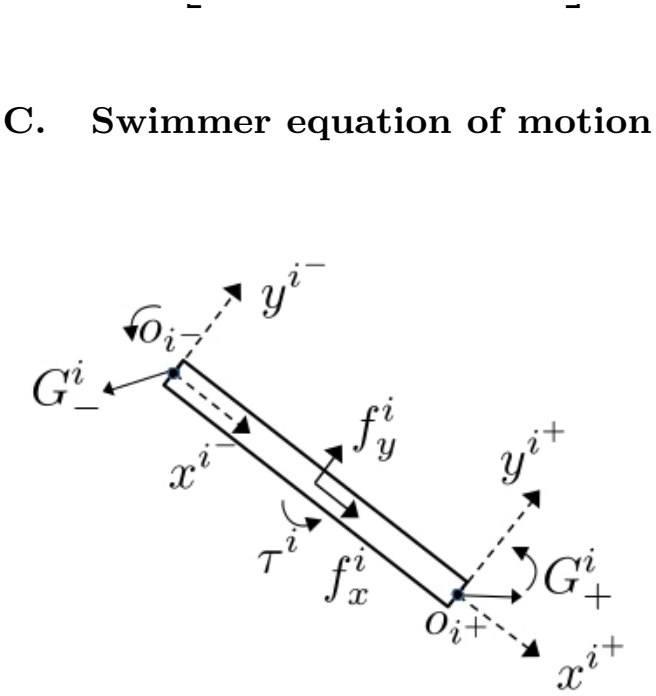
Free body diagram of a single segment. We attached to both ends of segment *i* two additional frames (*i*^*−*^ and *i*^+^) with the same orientation as frame *i*. We connected a spring from segment *i* to segment *i −* 1 at the origin 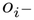 of the *i*^*−*^ frame, and similarly for *i*^+^. The wrenches exerted on segment *i* are as follows. 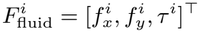 is the hydrodynamic force and moment from the surrounding fluid. 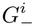, 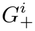 are the wrenches exerted at 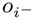 and 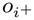 from springs connecting segment *i* to segments *i −* 1 and *i* + 1 respectively.

We applied the Cox [39, Eqn. 7.21] drag model for each cylindrical segment. The lateral drag force for a circular cylinder of radius *b* and semi-length *l* in a fluid of viscosity *µ* is

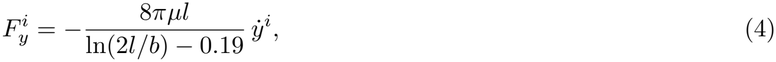

which we use to define a coefficient of drag *C*_*D*_ and compress as 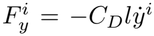. By further applying Cox resistive force theory, we took the forces generated by flows around each infinitesimal segment as independent and integrated to produce the full body wrench [40]. We calculated the torque on each segment as the integral of an infinitesimal torque from the lateral drag forces along the length of the segment, defining the ratio between the longitudinal and lateral drag coefficient to be a parameter *λ*. The drag wrench on a segment is

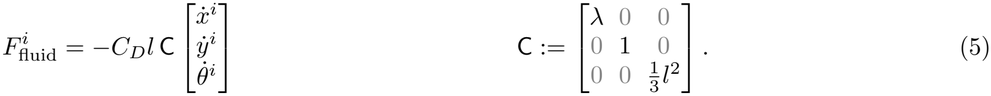

We computed the inertia of a segment as *I*_*i*_ = *ml*^2^*/*3 assuming *l ≫ b*, which gives

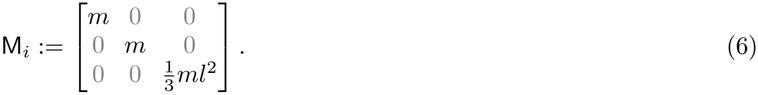

The spring connecting the segments has a stiffness *k* and a resting length of 0. The force 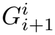 on segment *i* from the spring connecting it with segment *i* + 1 is

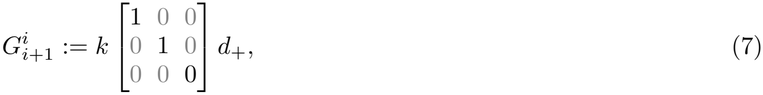

where 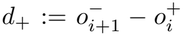 . We can get the spring force 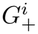 in frame *i* by multiplying 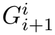 with the transpose of the appropriate adjoint matrix [41, Appendix A].

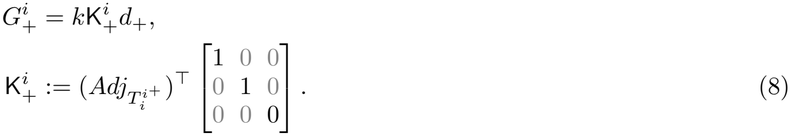

The force 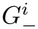 in the spring connecting the segment *i* and the segment *i −* 1 can be derived similarly.

Defining *q* := [*x, y, θ*] ^*⊤*^, this leads to the overall dynamic equation

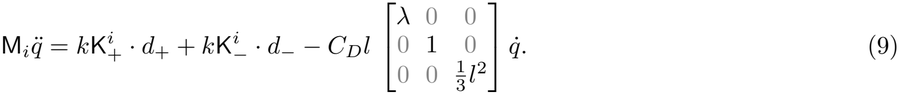

Dividing the first two equations by *m* and the final equation by *ml*^2^ would remove the inertia matrix from the left hand side, and give an equation for 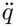 which has the same coefficient for 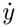 and 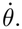. We chose to simplify the parameter identification process, and to instead treat all three components of the drag as independent.

Defining *κ* := *k/m* we have

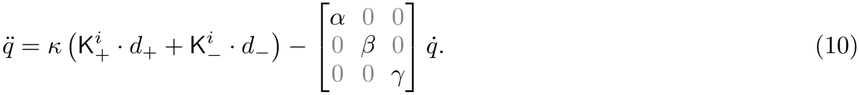

### D. Model parameters

To determine the reasonable range of values for the model parameters *α, β* and *γ*, we looked at studies that aimed to measure or estimate these values under different conditions.

The value of *β* depends on the dimension of the nematode body and *C*_*D*_. An adult *C. elegans* nematode has a length of about 1 *mm* and a width of about 70 *−* 80 *µm* [42]. Given that the density of an adult nematode is around 1.08 *g/cm*^3^ [43], the body mass is in the order of 1 *µg. C*_*D*_ *· l* has been estimated to be 128 *×* 10^*−*3^ *kg/s* [25]. As a consequence the values for *β* can go up to 10^8^, but for the actual motions we observed the results change very little for *β ≈* 2000 or higher.

The value for *β/α* varies widely between different studies. An early nematode model proposed a *β/α* of 10^4^, which emphasized that the lateral forces against the side of the groove would dominate over longitudinal friction [24]. Direct force measurement on nematodes held on to a moving stage yielded a ratio close to 1.4 [23]. Simulated nematode locomotion on agar estimated a ratio of 32 [16].

Our reduced parameter model has three parameters: *α* – longitudinal drag; *β* – transverse drag; and *γ* – rotational drag. From Eq. 9, we obtain *β/γ* = 1. For our analysis we fixed *β* = 2000 and *β/γ* = 1, while constraining *β/α* to the range [1, 1000] as a weak prior for Bayesian estimation. Note that this is not strict bound on *β/α*.

### E. Numerical simulations

We initialized each simulation using the nematode’s shape in the world frame from the first camera frame and the velocities in the body frame of the corresponding trial. The initial translational and angular velocities in the body frame were estimated using finite differences over the preceding frames. We used interpolation (`scipy.interpolate.interp1d`;[44]) to estimate both the nematode’s body shape and its rate of shape change between recorded timestamps (see appendix A and figure 9 for a comparison with an alternative interpolation method). Equation 9 gives the forces generated from the shape change. From these forces, we integrated the nematode’s dynamics to the next time step using a Dormand-Prince method of order 5 (`dopri5` from [45]) to simulate where the animal would be. At the next time step, we took the nematode’s recorded shape change and placed it at the simulated center of mass [46] to continue the simulation. This integration was repeated iteratively to simulate the nematode’s center of mass trajectory over time based only on the sequence of observed shape changes.

Note that it follows algebraically that any simulation of the same nematode swimming trial with different spring stiffness would result in the same simulated trajectories of the center of mass because the sum of spring wrenches on the entire nematode body should always be zero, and the input data constrains the relative locations of the segments to be the same. We therefore assumed the spring constant *k* to be 0.

### F. Parameter estimation from nematode data

We obtained *∼* 6380 cycles of locomotion data including only forward runs for 15 nematodes, with ages ranging from day 1 (L4+1) to day 10 (L4+10). Figure 1(a) shows an example trial. For each nematode at each day of age, we divided the locomotion data into multiple trials, each one undulation cycle long. We kept the nematodes with data available from both early adulthood (days 1-5) and later adulthood (days 6-10). In total, we used 3966 of these trials for parameter estimation and reserved the remaining trials as held-out data for subsequent validation and counterfactual analyses.

The number of available trials varied across nematodes and ages (see table 1). We used these trials to fit the multi-segment swimming model and identify optimal locomotion parameters using the BO-GP optimizer `skopt.Optimizer` [48]. We held *β* = 2000, as the estimated motion showed negligible changes beyond this value (figure 4) apart from a few outliers, while larger *β* values made the ODE system increasingly stiff and computationally expensive to integrate. For the BO-GP we used a product kernel of a Constant Kernel (initial amplitude 1.0, bounds 0.01-1000) and a Matern Kernel with *ν* = 2.5, per-dimension length scales initialized at 1.0 with bounds 0.01–10, normalizing the outputs (`normalize_y=True`), modeling Gaussian noise (`noise=“gaussian”`), and optimizing hyper-parameters with two restarts (`n_restarts_optimizer=2`). Bayesian optimization was performed using a Gaussian process surrogate model with the expected improvement (EI) acquisition function (*ξ* = 0.01). Each optimization was initialized with 10 evaluations and terminated when the best objective value failed to improve over the preceding 2^*p*^ + 5 evaluations, where *p* denotes the number of optimized parameters.

**TABLE 1.** Number of usable 1-cycle trials available for each animal on each day. A dash indicates that no usable data were available for that animal-day combination. Grayed-out entries indicate data excluded from the boxplots statistics in figure 6. Entries marked with a superscript asterisk (^*\**^) indicate data represented by cross markers in figure 6.

| Animal# | D1 | D2 | D3 | D4 | D5 | D6 | D7 | D8 | D9 | D10 |
|---|---|---|---|---|---|---|---|---|---|---|
| 1 | 31 | - | 52 | 41 | 36 | 38 | 30 | 40 | 48 | 21 |
| 2 | - | - | - | - | - | - | - | - | - | - |
| 3 | 31 | 15 | 31 | 43 | 55 | 58 | 40 | 40 | 27 | 12 |
| 4 | 33 | 43 | 46 | 40 | 53 | 65 | 17 | 12 | - | - |
| 5 | - | - | - | - | - | - | - | - | - | - |
| 6 | 1<sup>*</sup> | 34 | 47 | 41 | 52 | 61 | 39 | 46 | 59 | 48 |
| 7 | - | 60 | 70 | 56 | 31 | 32 | 18 | 35 | 21 | 12 |
| 8 | - | 48 | 50 | 57 | 41 | 41 | 6 | 13 | - | 7 |
| 9 | 19 | 78 | 39 | 44 | 20 | 62 | 41 | 51 | 16 | 8 |
| 10 | 2<sup>*</sup> | 54 | 50 | 35 | 14 | 53 | 18 | 58 | 8 | 29 |
| 11 | 39<sup>*</sup> | 24<sup>*</sup> | 40<sup>*</sup> | - | - | - | - | - | - | - |
| 12 | 42 | 45 | 38 | 36 | 25 | 34 | 31 | 24 | 24 | 39 |
| 13 | 28 | 44 | 33 | 26 | 16 | 28 | 23 | 12 | 16 | 8 |
| 14 | 18 | 52 | 51 | 16 | 40 | 28 | 9 | 38 | 31 | 63 |
| 15 | - | 44 | 46 | 38 | 10 | 26 | 10 | 4<sup>*</sup> | 8 | 36 |

**FIG. 4.**
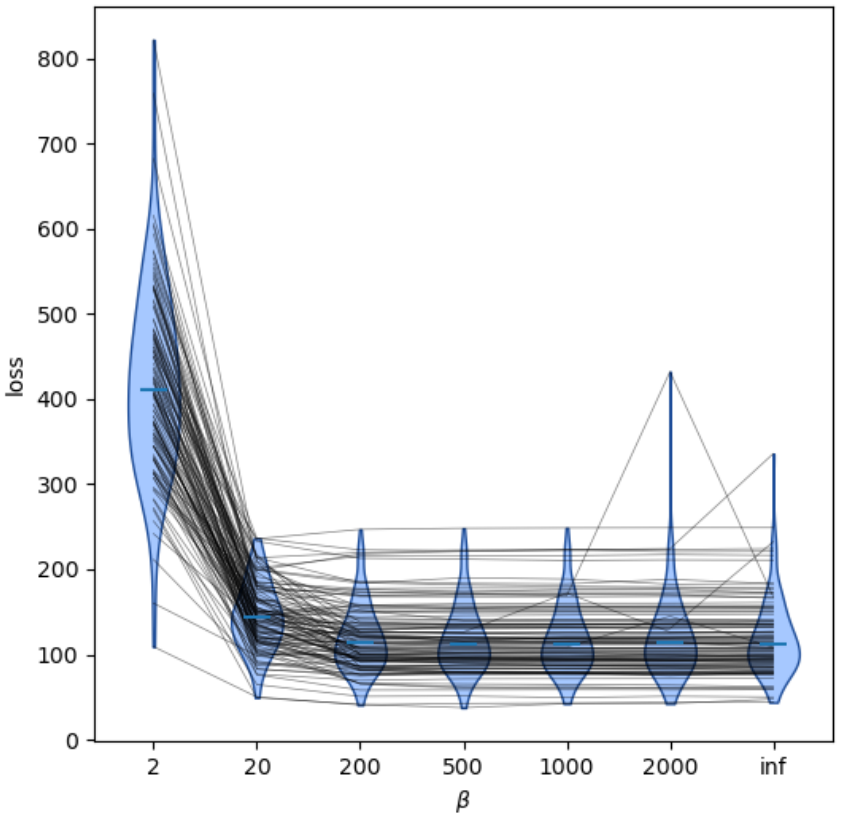
The goodness of fit (on held-out test data) across different values of *β*. We optimized *β/α* for different fixed values of *β* and evaluated the resulting loss on the test data. The *β* = *∞* case recovers the kinematic Purcell swimmer model [47], where locomotion is fully determined by the shape changes of the model.

We defined the optimal parameters as those that minimized the loss function defined below, representing discrepancies between the observed trajectories of living nematodes and the simulated trajectories from our model. In prior work, the loss in Padmanabhan *et al*. [49] used a scaled distance between corresponding points along the body centerline, and the loss in Keaveny and Brown [27] was the root-mean-squared error of the translational velocity. Here we use a loss function that takes into account both translational and rotational differences between the simulation and the living nematodes’ data. Let 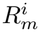 and 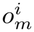 be the rotation matrix and origin of the *i*-th segment, and 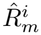 and 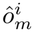 be the corresponding simulation results.

We defined the loss

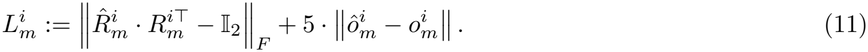

Any loss defined on the space of rigid body motion SE(2) must make an arbitrary choice how to trade off rotation error and translation error, since they have incompatible physical units. The Frobenius norm based metric 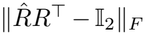 is a convenient way of computing 2^3*/*2^ |sin(*θ/*2) | for angle errors *θ*. An angle error of 90^*°*^ gives 2 units of loss, equivalent to 0.4 units of position error in our chosen weight scheme, where each body segment has a length of 2 units in the position coordinates.

We summed the loss of all the segments at the last frame *m*, leading to an overall loss function of

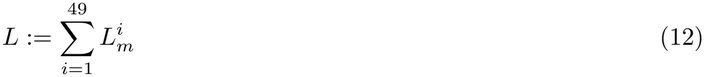

The initial range of parameters allowed by our prior might not be a good coordinate representation in which to run the optimization. To control for this, we sampled points from the prior in section II D and collected a cluster of points whose loss values lay in the lowest quartile (i.e., below the 25th percentile). We assumed this gave an approximate shape of the loss function basin near the optimum, and re-parameterized the optimization to use the standard deviation of this cluster. We performed the BO-GP in that re-parameterized space.

We used this BO-GP optimization for each animal on the trials available for each day for which we had data.

## III. RESULTS

### A. Validation against existing locomotion model

To sanity-check our model, we compared its predictions with Keaveny *et al*. [27]. The Keaveny *et al*. model adopted a continuum formulation of the body, but otherwise closely follows Purcell’s model for swimming at a zero Reynolds number [47]. Keaveny *et al*. computed forces as integrals along the body, rather than as discrete sums over segmented elements. Unlike our model, the Keaveny *et al*. model incorporated the body orientation from the data when predicting the trajectories – it is a translation-only model. In our comparisons with Keaveny *et al*. in this section, we overrode our orientation calculation to put both models under equivalent conditions. Without this, small orientation errors at the beginning of a trial can produce large final state errors even when the model performs perfectly during the rest of the trial.

### B. Position Prediction Errors

The predicted center-of-mass trajectories of our model with *β* = 2000 (with orientation override) closely agreed with Keaveny *et al*. whenever the two are evaluated using the same ratio of lateral to longitudinal drag. After one cycle of locomotion, the discrepancies in the predicted center-of-mass position between the two models are 0.54 *±* 0.38 (%bodylength), while the differences of Keaveny *et al*. model and our model to the ground truth are 1.95 *±* 1.66 (%bodylength) and 1.98 *±* 1.66 (%bodylength), respectively. This establishes that for the nematode motions observed in our data, our model is as predictive as Keaveny *et al*..

### C. Ratio of Transverse to Longitudinal Drag

Using the method described in section II F we identified the *β/α* values for the available data (see table 1). In figure 6 we show our key result – *β/α* distributions varied systematically with nematode age. Using the distribution of ages 5 days and up as a reference, the younger animals were significantly out of distribution, whereas for older animals the test failed to reject the null. That there was a systematic change in nematode mechanical model parameters was also clear when we applied the counterfactual day 2 parameter to nematode motions in the following days, showing that if that parameter had applied the animals would have moved faster (see figure 8).

To illustrate this effect we took randomly selected long segments of motion of nematode #1 and compared its observed center of mass trajectory with trajectories produced from counterfactual *β/α* obtained on other days of #1’s life (see figure 7, Videos 2, 3, and 4). This showed that the parameter estimated for the same day provides much better correspondence than the parameters identified for other days. Day 3 and day 9 parameters produce notably different predictions, especially with respect to the length of the predicted trajectories, i.e. locomotion speed. Assigning middle-aged nematodes of day 5 the *β/α* parameter estimated for young adults of day 1, recovered a median of 76% (mean 139%) of the age-related reduction in translational speed. This suggests that the age-related change in frictional asymmetry accounts for a substantial fraction of the observed locomotor speed decline.

## IV. DISCUSSION

We presented a dynamical biomechanical model for *C. elegans* locomotion shown in figures 2 and 3, inspired by, but distinct from, the classical Purcell swimmer [47]. Our model is a dynamics model, characterized by parameters *α, β*, and *γ*, respectively the coefficient modifiers of the drag along the body, across the body, and for body rotation, and represents the nematode body as a chain of elastically linked rigid body segments. Our model predictions approached those of a Purcell swimmer, in alignment with prior work [27] (see figure 5). Through a series of analyses and counterfactual tests, we showed that the model parameter *β/α*, which represents the ratio of transverse to longitudinal drag, changes over the course of life of *C. elegans*.

**FIG. 5.**
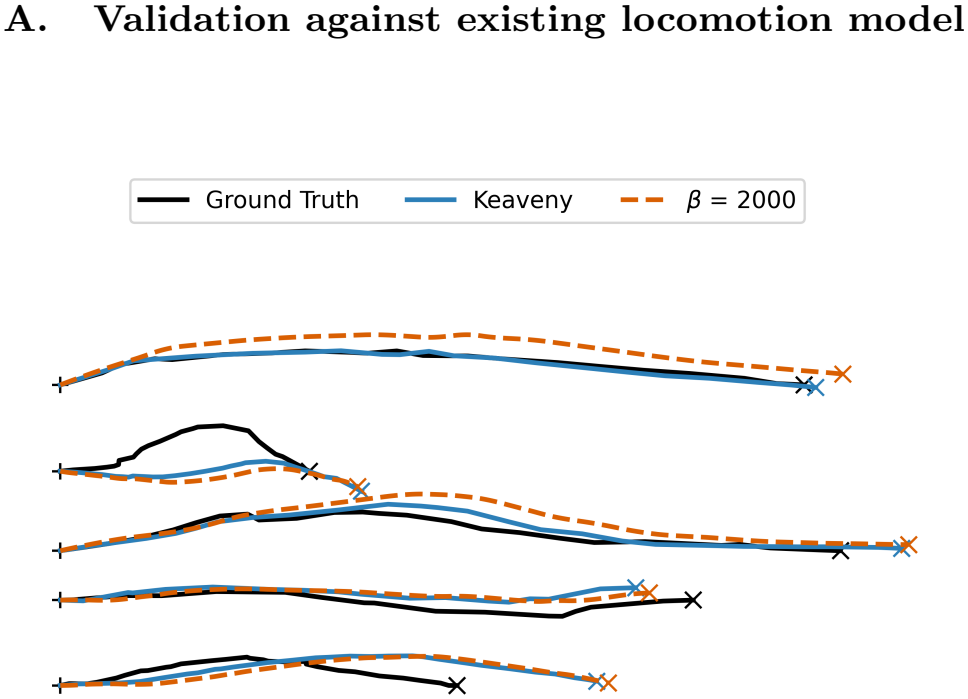
Nematode center of mass (COM) trajectories. We plotted the center of mass for the ground truth nematode data (black), the predicted path from Keaveny and Brown [27] (blue) and our model (dashed orange) at *β* = 2000 (see Eqn.10) with known ground truth orientation. All the trajectories start from the same position and orientation (+ marker), and end after one undulatory cycle from the start (x marker). We used the optimized parameters from our optimization procedure for the models. Plots show that our dynamic model with its low *β* performs similarly to the established Keaveny *et al*. kinematic model. The Keaveny *et al*. model is a version of the Purcell Swimmer model, which is the expected limit *β → ∞* of the dynamics.

In our estimation procedure we held fixed *β/γ* = 1 and *β* = 2000. We showed that this choice of *β* does not affect the results much, compared to the *β → ∞* assumption that Purcell’s classical work and Keaveny *et al*. use (see figure 4); however, it allows us to use a dynamical model instead of a quasi-static one. The use of dynamics will allow the model to be extended to include muscle activation modeling in future work. We estimated the model parameter *β/α* — the “drag asymmetry (ratio)” between sideways and forward motion — on each day of adulthood for each animal, spanning Day 1 (young adults) to Day 10 (aged adults). We obtained the values by using Bayesian optimization to minimize a loss computed from position prediction error over a cycle of motion. The results allowed us to see how drag asymmetry changes across individual nematodes as they age.

We found that the *β/α* drag asymmetry exhibits a *×* 4 decrease as nematodes age, shifting from a median of 50.73 in animals on Day 1, to a median of 12.71 in the same animals of Day 5 and older (figure 6). It also undergoes a pronounced change in its spread (figure 6). This finding suggests both an aging-related decrease in nematode drag asymmetry and a tendency for less heterogeneity in individual drag asymmetry as nematodes age. The change in drag asymmetry contributes to a pronounced difference between the motion of a young nematode of day 3, and the same animal later in its life, e.g., on day 9 (figure 7). By applying the counterfactual parameter values it becomes evident that the same motions with the parameters of a younger animal will, all other things being equal, make the nematode move faster, accounting for over 70% of the age-related speed decline between ages 1 and 5 days. Our findings in figure 8 show that the age-dependent change in drag asymmetry can quantitatively explain a substantial component of locomotor speed decline in aging *C. elegans*.

**FIG. 6.**
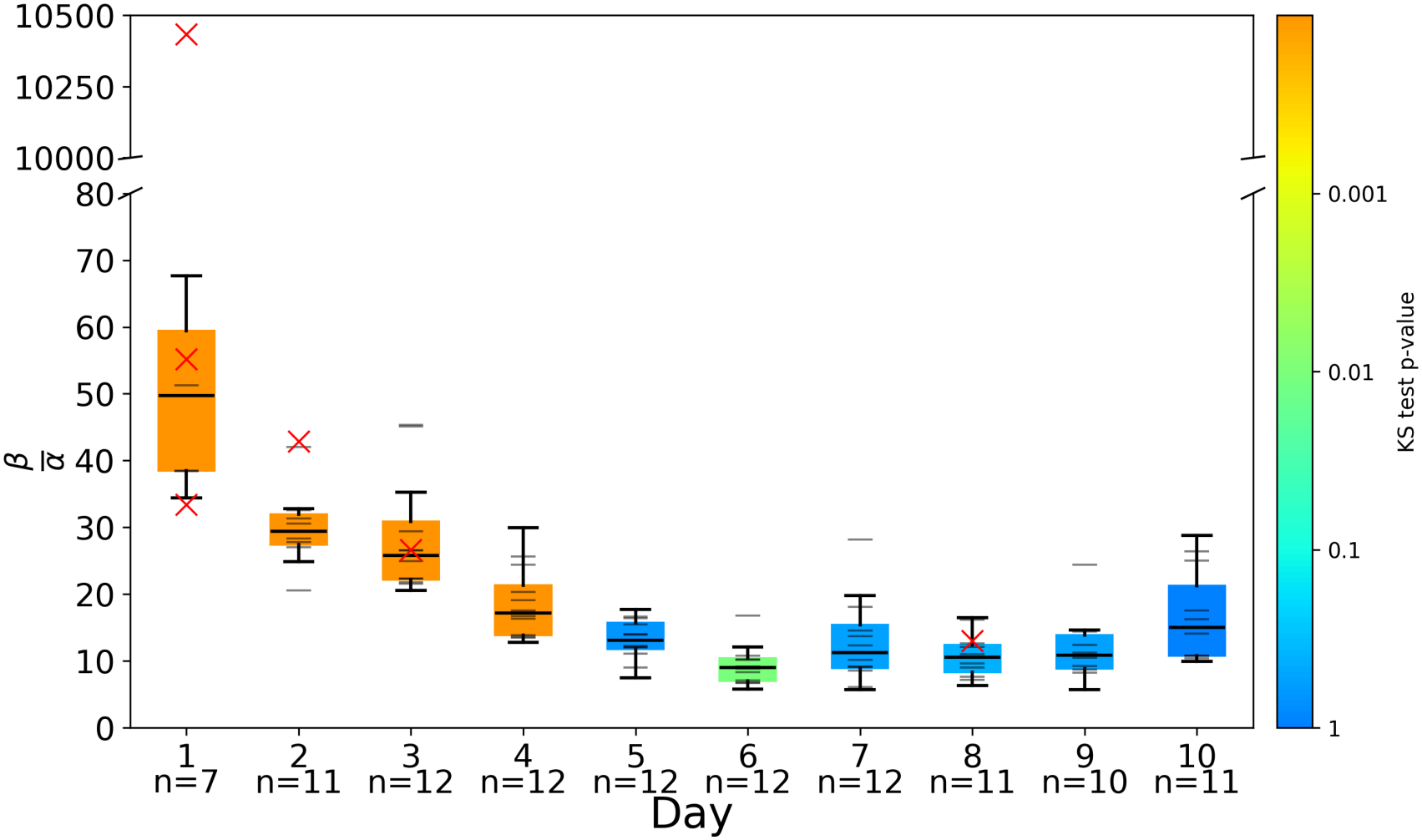
The distribution of *β/α* by nematode age. We plotted the distribution by age cohort (number of animals *n* shown for each day), using a box-plot (blue box 25th to 75th percentile; black line marking median; whiskers to the most extreme value within 1.5 *×* IQR). The sample size (*n*) indicated below the x-axis varies across days because consecutive trials were not available for every animal at every age, and some animals had too little data for a useful comparison across ages and were therefore excluded from the statistics and not counted in *n* (red cross markers). To compare distributions we show p-value of a one-sided two-sample KS test (colors of box plots) comparing each day to a pool of 5 days. For days 1–4, the reference distribution consisted of pooled data from days 5–9; for days 5–10, the reference consisted of the other late-adult days in the range 5–10, excluding the day being tested.

**FIG. 7.**
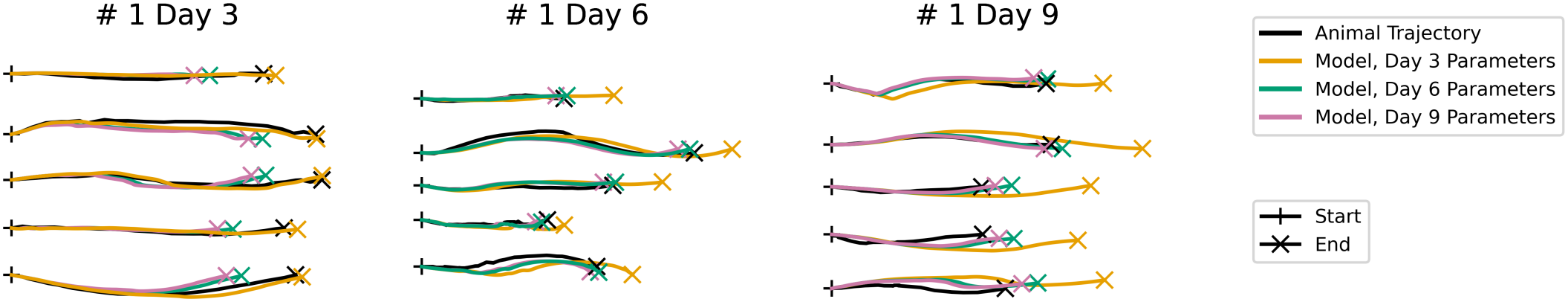
Nematode trajectories with counterfactual model parameters. To illustrate the effect of the parameter changes we identified, we plotted the trajectory of a typical nematode (animal # 1 in the dataset) on days 3, 6, and 9 (left, middle, right). All the trajectories start at the same position and orientation (+ marker), and we indicated multiples of 1 undulatory cycle (*×* marker) – the duration we used to identify the parameters. Each day we included the true nematode along with trajectories predicted using parameters identified on days 3 (orange), 6 (green), and 9 (pink).

**FIG. 8.**
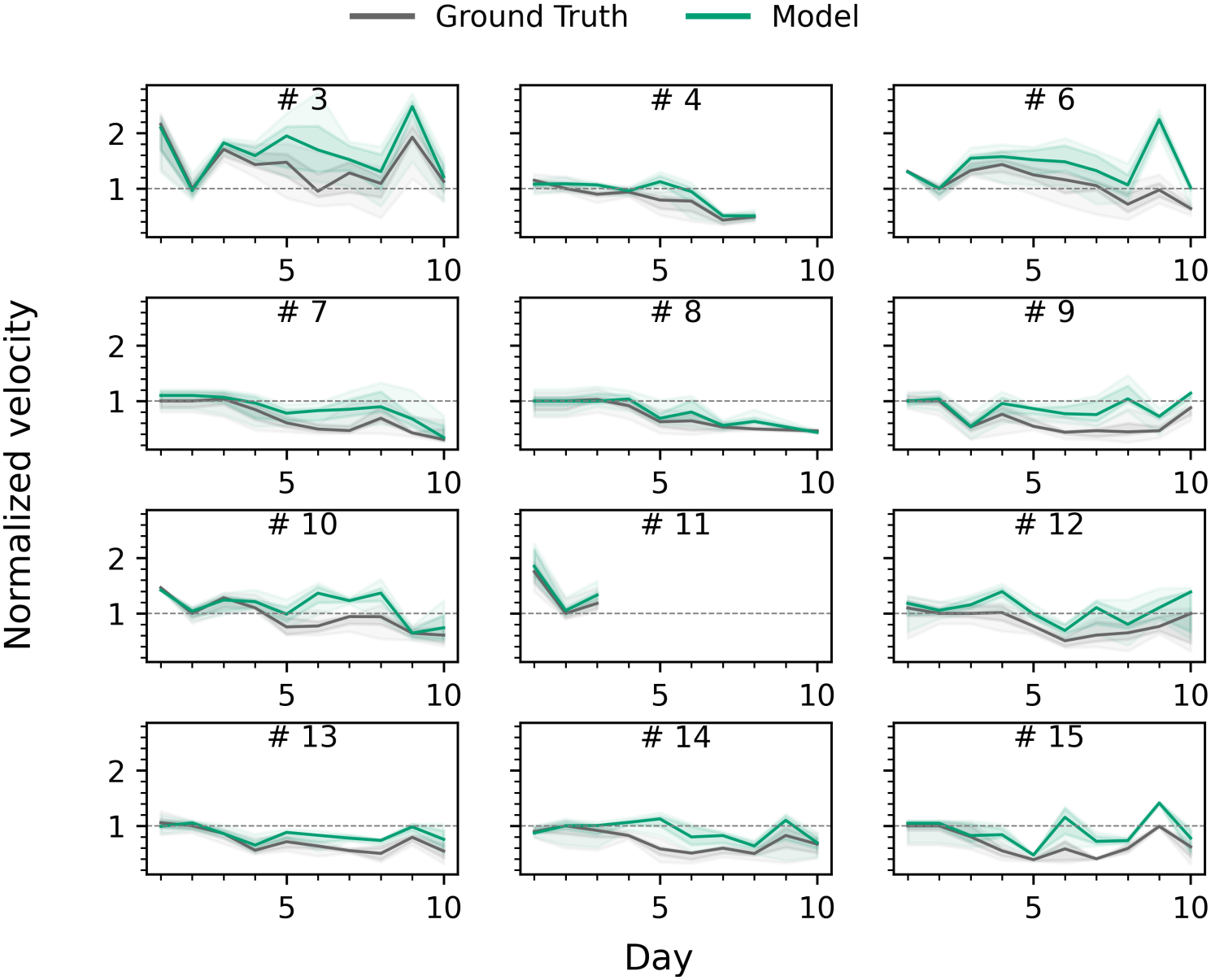
The median translational speed of individual animals across days. Each panel shows the normalized velocity relative to day 2 median of one animal. Only animals with available day 2 trials are included. Lines indicate median normalized velocity, with shaded regions representing the interquartile range (25th–75th percentiles) and the 5th–95th percentile range. The grey ribbon represents the distribution of speed of the actual ground truth animal data across different days. The green ribbon shows counterfactual model predictions obtained by replacing each animal’s age-specific *β/α* with its day 2 optimized value.

Our approach identifies parameters in the mechanical model that links body shape changes to body motion. By comparing the effect on individual animals of same-day out of sample estimated parameters and counterfactual parameters from other days, we are confident that the change in parameters does account for large changes in locomotion all on its own. We conclude that we have detected an age-related shift in body-environment interactions, rather than merely a behavioral change in the body shapes produced.

It is important to note that, although we observe age-related changes in body kinematics, including a decline in undulation frequency (see figure 10), we do no make any claims as to *why* body shapes are different at different ages of a nematode — this could be due to the changes in mechanical body-environment interaction, and to changes in the nervous system and sensory feedback. Nevertheless, we note that the changes we identified in drag asymmetry likely alter the optimal gaits for behaviors such as foraging and escape.

Because we controlled for body shape, we can conclude from our results that a large fraction of the age-related locomotor difference between young and old nematodes is not explained by the changes in body shapes and undulation speed alone. This subsumes explanations based on wave number, amplitude, and frequency, since our analysis re-used older body shapes with younger body *β/α* drag asymmetry parameters.

A possible physical basis for the age-dependent reduction in drag asymmetry is the remodeling of the cuticle–substrate interface. The *C. elegans* cuticle is covered in pronounced circumferential annuli and furrows that contribute to its anisotropic mechanical properties [50, 51]. These structures become progressively flattened and the cuticle is increasingly disrupted with age [52]. Recently Pidde *et al*. [31] proposed that the structured cuticle can increase frictional coupling to the substrate, and identified the annuli as elements involved in conveying mechanical forces to touch-sensing neurons. Our findings on drag asymmetry may be capturing, at least in part, the effective macroscopic consequence of nano-scale and micro-scale changes in cuticle–substrate contact. Because surface topography can influence frictional coupling, age-related remodeling of these structures could alter the directional interaction between the animal and its substrate, thereby contributing to reduction in drag asymmetry. Our findings suggest a testable hypothesis for a follow-up study: the state of cuticle furrows is a mediating variable between age and the drag asymmetry observed from locomotion data.

Moreover, our findings suggest that the subtle lateral slip that has been described in crawling *C. elegans* [53, 54] could increase as nematodes age as a result of aging-related decrease in friction asymmetry.

Our work here is only the start of a greater story: how does aging affect *C. elegans* locomotion? We aspire to tease apart the contributions of neural and mechanical changes across relevant mutant strains, to gain important insights as to the precise causes of aging related locomotor decline in *C. elegans*, and by analogy, aging decline in other animal species. We believe the approach we presented here is an important step in that direction.

## ACKNOWLEDGMENTS

The authors would like to thank Maria Schiavone for help with data acquisition. Strains were provided by the CGC (Caenorhabditis Genetics Center), which is funded by National Institutes of Health Office of Research Infrastructure Programs (P40 OD010440). EG was the recipient of National Institutes of Health-National Institute on Aging K01-AG057833 award, and her research is supported by her Wayne State University startup funds.

## Appendix A: Interpolation

Although linear interpolation provides a simple way to estimate body shape and shape-change velocities between recorded timestamps, it may introduce errors when used with a fifth-order Dormand–Prince integrator. To assess the sensitivity of our predictions to the interpolation method, we compared the predicted nematode locomotion obtained using linear interpolation (`scipy.interpolate.interp1d`) and radial basis function (RBF) (`scipy.interpolate.RBFInterpolator`) interpolation.

Figure 9 shows a histogram of the differences in predicted displacement over one locomotion cycle, normalized by the standard deviation of one-cycle displacement for each nematode on each day. The differences between the two interpolation methods are approximately 3% of the natural cycle-to-cycle variability for most animal-day combinations, suggesting that the choice of interpolation method has a relatively small effect on the predicted locomotion.

**FIG. 9.**
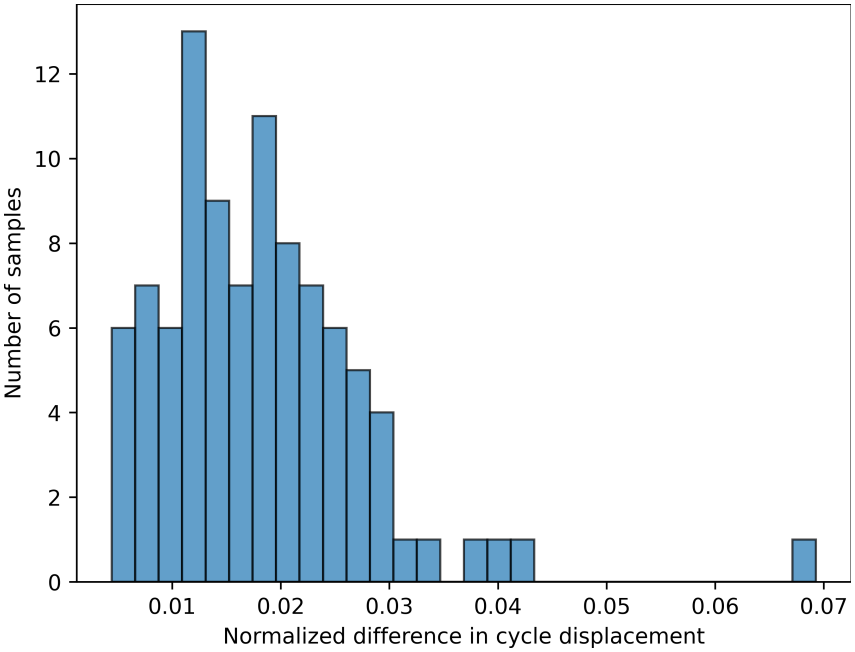
Histogram of the differences in predicted translational displacement over one locomotion cycle between linear and radial basis function (RBF) interpolation, normalized by the standard deviation of cycle-to-cycle displacement for each nematode on each day. Each sample represents one animal–day combination.

## Appendix B: Number of Trials

Undulation frequency was estimated from the temporal evolution of the phase of the nematode’s body undulation. The phase at each time point was obtained using Phaser [56]. For each continuous trajectory, a linear regression was performed between the unwrapped phase, *ϕ*(*t*), and the time, *t*. The slope of this fit corresponds to the angular frequency *ω*, such that *ϕ*(*t*) = *ωt* + *ϕ*_0_, where *ϕ*_0_ is the fitted phase offset. The frequency of the wave in cycles per second (Hz) was then calculated as 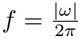 . For each nematode on each day, we obtained the average wave frequency (see figure 10) from all available trajectories. The wave frequency of the nematodes declines with aging, which agrees with the trend in [18, 55]. Our measured frequencies generally fall between the escape response in [18] and the forward crawling in [55].

**FIG. 10.**
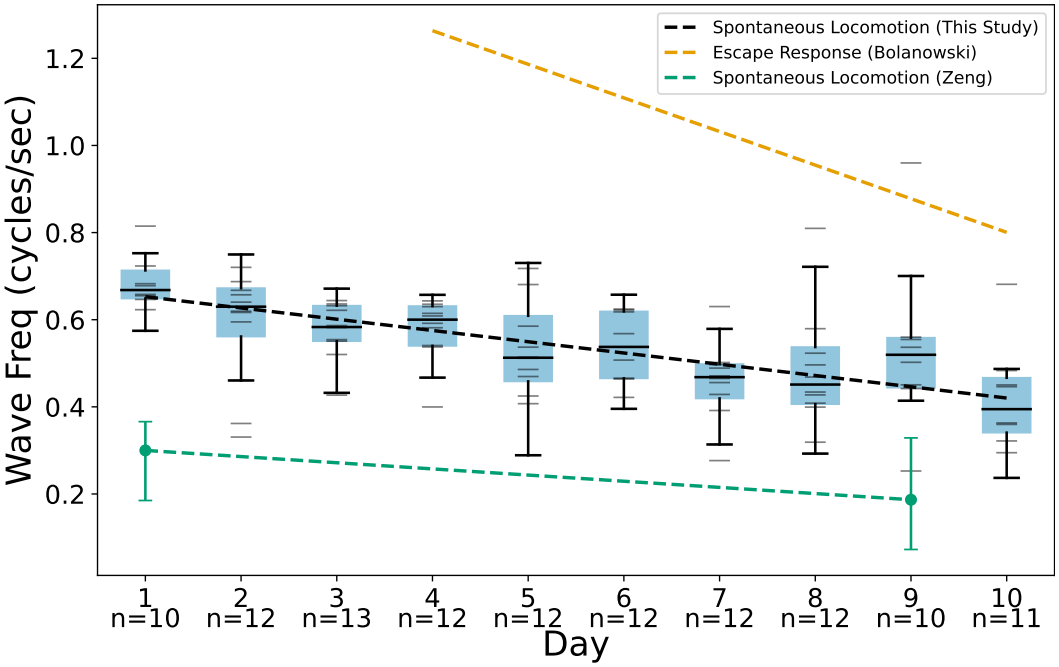
The distribution of frequency of undulation by age cohort (size n shown for each day), using a box-plot (blue box 25th to 75th percentile; whiskers to the most extreme value within 1.5 *×* IQR; thick black line marking median; thin black line marking individual animals). The dashed black line represents a linear regression of the median wave frequency. The orange dashed line represents the results reported in [18], in which the tails of the nematodes were prodded with a needle and exhibited escape response. The green dashed line represents the median reported in [55], in which nematodes were freely crawling without stimulation; the corresponding bars indicate the range defined by 1.5*×*IQR.

